# Simulations reveal how αβ-tubulin oligomer:oligomer reactions and GTP hydrolysis control microtubule nucleation

**DOI:** 10.64898/2026.12.13.773703

**Authors:** Lauren A McCormick, Luke M Rice

## Abstract

Microtubules are polymers of αβ-tubulin that undergo GTPase-dependent assembly dynamics and play essential roles in eukaryotic cells. Cells regulate and reshape microtubule networks in part by controlling when and where new microtubules form, a process called nucleation. Our understanding of nucleation mechanisms remains primitive because quantitative biochemical information about αβ-tubulin:αβ-tubulin interactions has been lacking, as well as a general way to simulate and thereby elucidate the earliest oligomerization sequences. Here we build on recent strength measurements of nucleotide state-dependent αβ-tubulin:microtubule interactions to develop kinetic Monte Carlo simulations that predict the earliest pathways of spontaneous nucleation. The results reveal that αβ-tubulin assembly intermediates elongate more readily than they widen, that lateral growth is initiated by reactions involving αβ-tubulin multimers, and that GTPase activity preferentially erodes and destabilizes the oligomers that are most important for growing wider. Templates stabilize early intermediates and promote lateral growth, with template width determining whether initial assemblies adopt narrow, erosion-prone or wider, more stable configurations.

**Summary:** This study uses simulations to reveal how microtubules spontaneously form from αβ-tubulin heterodimers. It shows that early assemblies must grow wider by accumulating new tubulin layers before GTP-driven destabilization erodes them, identifying a kinetic race that limits spontaneous microtubule assembly.

## Introduction

The microtubule cytoskeleton is an adaptive protein network that organizes intracellular space, drives chromosome segregation, and provides tracks for cargo transport in eukaryotic cells (reviewed in (Gudimchuk and McIntosh, 2021). Microtubules are built from αβ-tubulin heterodimers that form head-to-tail longitudinal protofilaments, which associate laterally to make a hollow tube. Microtubules display dynamic instability: individual polymers switch stochastically between growing and rapid shrinking. Dynamic instability allows microtubule networks to remodel rapidly in response to cellular needs and is essential for processes ranging from cell division to platelet shape maintenance (Brouhard, 2015; Chung et al., 2021; Gudimchuk and McIntosh, 2021; Mitchison and Kirschner, 1984).

Cells control microtubule network organization in part by regulating nucleation, the process by which new microtubules are formed. *In vivo*, microtubule nucleation is commonly promoted by γ-tubulin ring complexes that provide a structural template for microtubule assembly (Brito et al., 2024; Consolati et al., 2022; Consolati et al., 2020; Imasaki et al., 2022; McManus et al., 2026; Serna et al., 2026). Other proteins, such as TPX2, XMAP215/ch-TOG, augmin, and CAMSAP further regulate the spatial and temporal regulation of nucleation (Consolati et al., 2020; Imasaki et al., 2022; McManus et al., 2026; Popov et al., 2002; Roostalu et al., 2015; Scrofani et al., 2024; Zhang et al., 2017). Despite recent progress (reviewed in (McIntosh, 2025)), the quantitative biochemical mechanisms underlying microtubule nucleation remain poorly understood (reviewed in (Roostalu and Surrey, 2017)). One challenge is that early nucleation intermediates are rare, transient, and difficult to observe directly. Moreover, there have been conflicting models about the strength of αβ-tubulin:αβ-tubulin interactions and how they depend on nucleotide state (Cleary et al., 2022; Coombes et al., 2013; Gardner et al., 2011; Gudimchuk et al., 2020; Margolin et al., 2012; VanBuren et al., 2002; Zakharov et al., 2015). As a result of these obstacles, fundamental questions such as how GTPase activity affects assembly pathways, and whether reactions involving αβ-tubulin oligomers are relevant, remain debated.

Structural and single-molecule studies have increasingly resolved how the nucleotide bound to β-tubulin governs microtubule lattice conformation, tubulin interactions, and microtubule end structure during growth (Alushin et al., 2014; Maurer et al., 2012; Mondal et al., 2025; Roostalu et al., 2020; Zhang et al., 2015). Yet recent biochemical measurements of the affinities of longitudinal and lateral αβ-tubulin:microtubule interactions, and how they depend upon nucleotide state (McCormick et al., 2024; Mondal et al., 2025), have not been integrated into models of nucleation. Furthermore, no models have incorporated and tested the effect of GTPase activity and GDP-tubulin on spontaneous assembly.

Here, we translate these recent biochemical measurements into predictions of spontaneous nucleation pathways using kinetic Monte Carlo simulations analogous to those (Cleary et al., 2022; Kim and Rice, 2019; McCormick et al., 2024; Piedra et al., 2016; VanBuren et al., 2002) used to simulate microtubule polymerization dynamics. Our new simulations reveal that compact ‘rectangular’ species dominate the early assembly pathway of nucleation, and that these species grow faster the larger they get. These results are broadly consistent with predictions from an earlier, approximate model (Rice et al., 2021) with notable differences. The dominant oligomers in simulations tend to be longer and narrower than in earlier work, and interactions involving αβ-tubulin oligomers are more prominent. These differences are direct consequences of stronger longitudinal and weaker lateral interactions than used in prior work. Moreover, the simulations reveal that GTPase activity disproportionately destabilized the small, two-protofilament wide intermediates that most limit the rate of assembly. By providing a wide template, nucleators overcome the affinity barrier to lateral growth and GTPase-driven poisoning of the narrowest oligomers. The simulations suggest that overcoming GTPase may be the more important contribution. The results collectively establish a biochemical baseline for understanding how αβ-tubulin:αβ-tubulin interactions shape nucleation, and provide a quantitative framework to test mechanisms of templated nucleation and nucleation regulatory factors.

## Results

### Layer-based accretion of rectangular oligomers

To translate recent measurements of αβ-tubulin:microtubule interaction affinities (Mondal et al., 2025) into predictions about spontaneous assembly in a way that could also account for GTPase activity, we sought to develop a simulation framework that was not subject to the limitations of an earlier accretion model (Rice et al., 2021). We adapted and generalized the code that we use to simulate microtubule dynamics (Cleary et al., 2022; Kim and Rice, 2019; McCormick et al., 2024; Mondal et al., 2025; Piedra et al., 2016) so that it could simulate nucleation of a new microtubule (Supplemental Figure 1). In the new model, simulations do not require a microtubule ‘seed’: they can instead begin from a variety of starting points: a single αβ-tubulin, a user-specified αβ-tubulin oligomer, or from a fixed template to mimic a nucleation factor. This new model overcomes two important limitations of the prior deterministic approach (Rice et al., 2021): a reliance on approximate rate laws, and the inability to incorporate GTPase activity. As in prior work, new αβ-tubulin subunits can make longitudinal (head to tail) and lateral (side to side) interactions, and assembly proceeds through stochastic association and dissociation events at available tubulin binding sites (Figure 1A). Unlike deterministic mass-action approaches, which report population-averaged fluxes, the new kinetic Monte Carlo model resolves individual assembly trajectories, allowing us to explicitly observe the discrete sequences of events by which a tubulin oligomer commits to productive growth.

**Figure 1.**
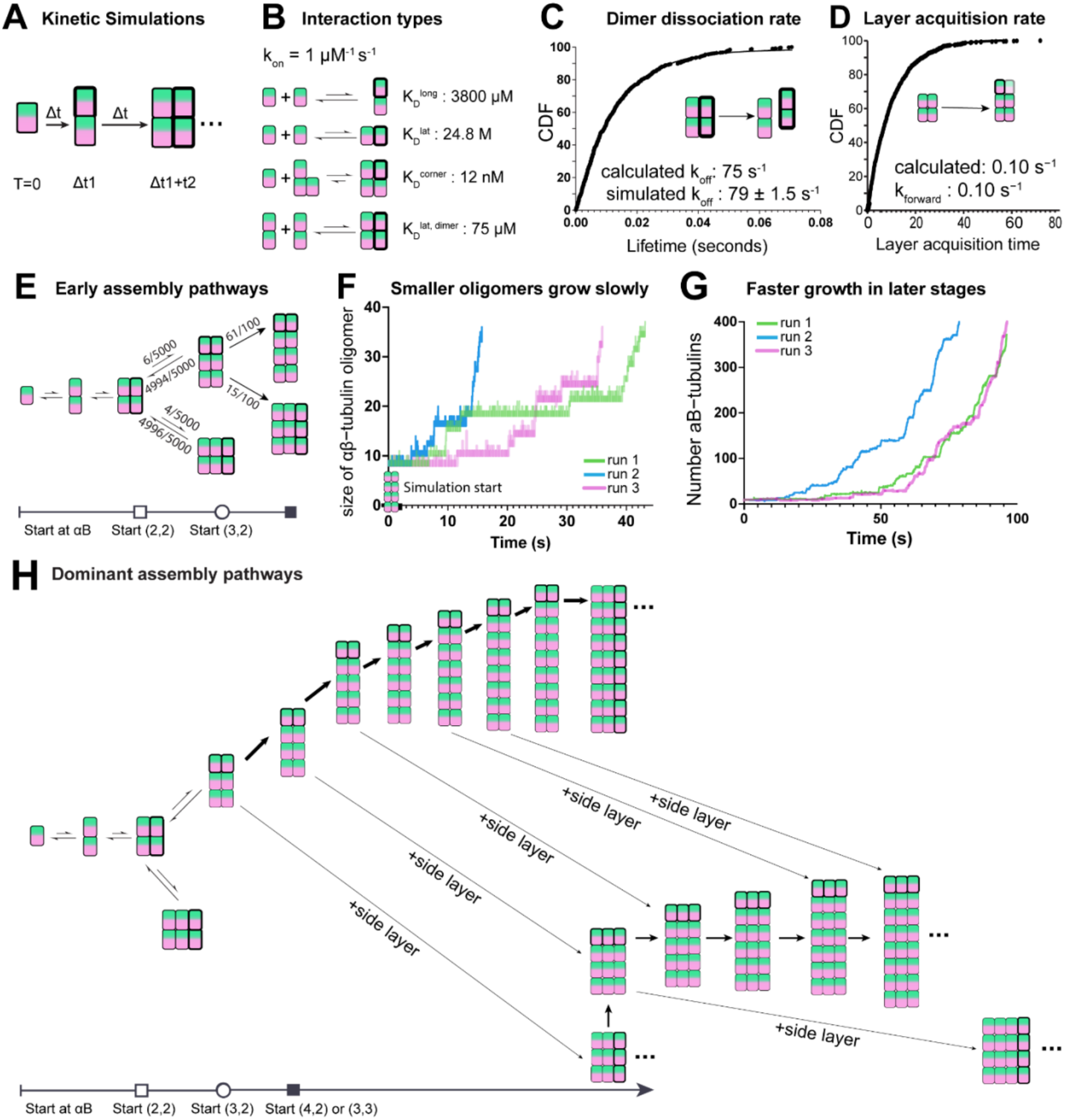
Layer based accretion of rectangular oligomers. **A)** cartoon of kinetic Monte Carlo simulations beginning from one unpolymerized αβ-tubulin heterodimer, Δt denotes timesteps between each event. **B)** simulation parameters and types of interactions. **C)** Exponential fit to a cumulative density function in which simulations initiated from a tetramer and grew or fell apart (500 independent simulations). **D)** simulations initiating from a tetramer that does not dissociate, allowing growth to capture the rates of layer addition (1000 independent simulations). **E)** simplified assembly pathways showing the earliest stages of assembly, from forward flux sampling. **FG)** tubulin vs. time traces of simulations initiating from a (4, 2) oligomer. **(H)** simplified productive assembly sequences from simulations initiated at a (4,2) oligomer, or a (3,3)-wide oligomer, 10 simulations per condition. Thick arrows denote more common assembly pathways than thin arrows.

As a first test of the new method, we asked whether results from the Monte Carlo-based simulations were consistent with those from the earlier, mass-action-based layer accretion model (Rice et al., 2021). We ran stochastic simulations using the same αβ-tubulin:αβ-tubulin interaction strengths as in the mass-action-based model (Figure 1B). To validate that the simulations produced results consistent with the biochemical parameters, we compared the simulated timescales for specific reactions to their theoretical values. The theoretical and simulated lifetime of the smallest oligomer of appreciable size, a (2,2) αβ-tubulin “tetramer” (Figure 1C), and the theoretical and simulated rate of adding a new tubulin layer on one of its exposed edges (Figure 1D), validated the new kinetic Monte Carlo model. Nucleation is a rare event, and consistent with this no simulations starting from a single αβ-tubulin produced a microtubule in the time simulated. To increase the size of αβ-tubulin oligomers accessible in simulations, and to enrich for the trajectories that lead from one αβ-tubulin to a small tubulin oligomer, we used forward flux sampling approaches (Allen et al., 2009; Escobedo et al., 2009) and initiated simulations from the smallest tubulin oligomer that was potentially long-lived enough to grow larger: a 4-tall 2-wide (4,2) “octamer”.

Simulations initiated from a (4,2) octamer showed “stairstep” increases in tubulin number during early assembly (Figure 1F). Each “step” reflects the initiation and filling of a new αβ-tubulin layer on an edge, and the long plateaus between steps indicate that early growth is limited by the barrier to initiating a new layer. The stairstep pattern therefore identifies layer initiation, particularly lateral (side) layer initiation, as a kinetic bottleneck of early assembly. Larger oligomers grew faster because their longer edges present more sites at which a new tubulin layer can initiate. This progressively lowers the barrier to layer initiation as the oligomer grows, leading to the rapid growth observed in the later stages of assembly (Figure 1G). Simplified diagrams illustrate that spontaneous assembly proceeds by sequences of successively larger rectangular oligomers that grow by adding new tubulin layers to their exposed edges, and that oligomers tend to elongate more readily than widen (Figure 1H). Thus, the more general stochastic simulations produce assembly sequences consistent with the earlier approximate accretion model (Rice et al., 2021), validating the approach.

### Stronger longitudinal interactions bias assembly toward long, narrow oligomers

New biochemical measurements of tubulin:microtubule interaction affinity (Mondal et al., 2025) differ significantly from prior assumptions (Rice et al., 2021; VanBuren et al., 2002). Most notably, the measured longitudinal (head-to-tail) interaction of 27 *μ*M was ∼100-fold stronger than that used previously (Figure 2A) (Mondal et al., 2025). Higher-affinity longitudinal interactions and lower-affinity lateral interactions are predicted to have multiple consequences relevant to nucleation (Figure 2B): stronger longitudinal interactions will yield higher concentrations of αβ-tubulin “dimers” and “trimers”, and weaker lateral interactions reduce the stability of the ‘dimer reactions’ that were previously postulated to dominate lateral growth. To understand how the pathway and kinetics of nucleation pathways would be affected, we performed simulations using these new affinities.

**Figure 2.**
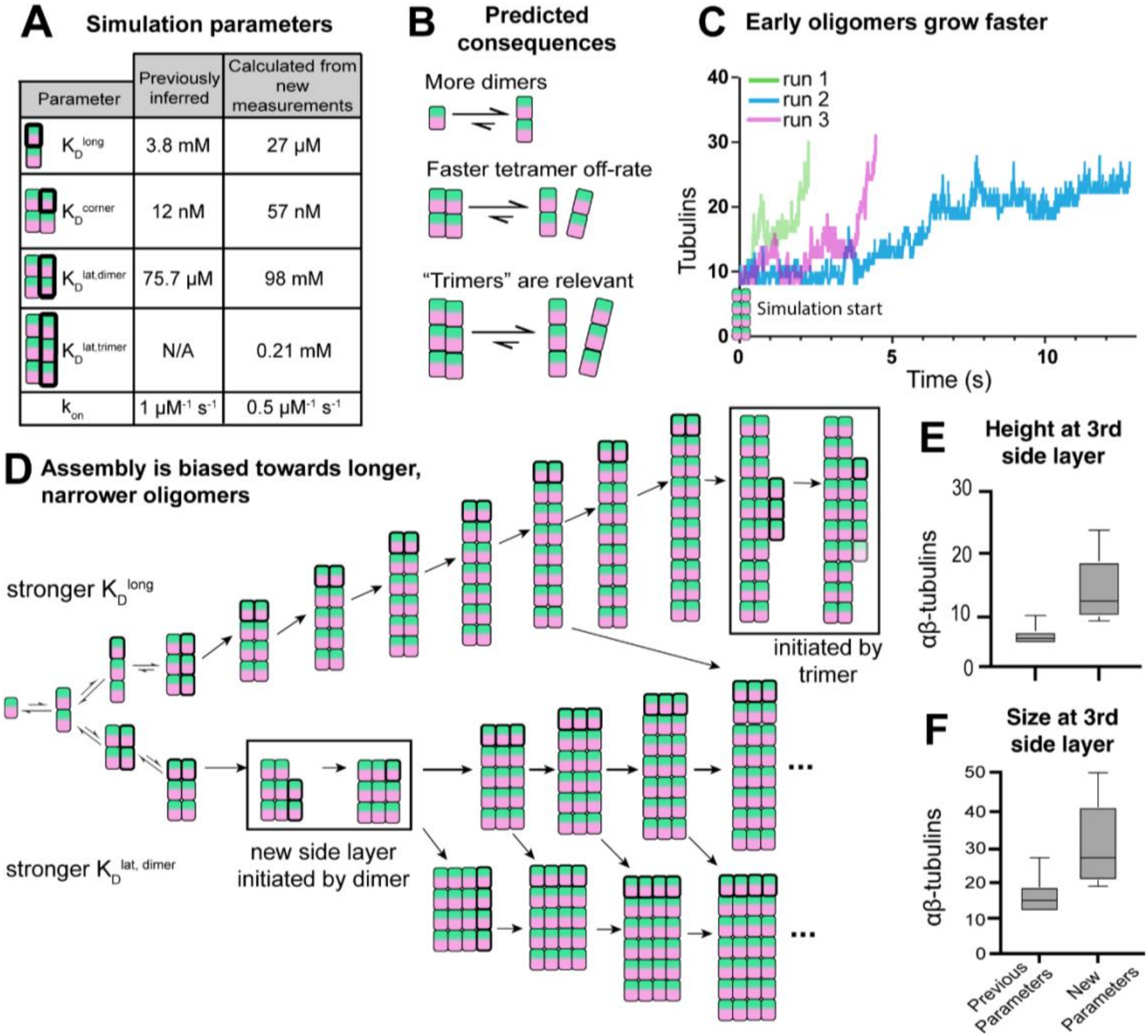
New parameters indicate multimer addition and kinetic challenge of growing wider. **A)** Comparison of simulation parameters using new estimates for the on-rate constant (k_on_) and interaction affinities (K_D_). **B)** Predicted effects of the new parameters, note that an αβ-trimer reaction is now permissible. **C)** tubulin versus time traces showing layer accretion and some backtracking in the early stages. **D)** productive assembly pathways using the newer parameters (top) contrasted with those only observed when using prior parameter set (bottom), showing that oligomers tended to grow taller than wider. **(E)** The oligomer height at which it acquires a third αβ-tubulin layer on either side, and **(F)** the oligomer size (in αβ-tubulins) at which it acquires the third αβ-tubulin layer on either side.

The stronger longitudinal and weaker lateral affinity gave rise to substantially different simulated assembly pathways. Longitudinal dimers were more abundant, as expected, but ‘dimer reactions’ contributed much less to productive assembly because their dissociation rate was so fast. A notable consequence of this is that the two-tall, two-wide tubulin tetramer was no longer a viable entry point for accretion (higher-order oligomerization): its lifetime was greatly reduced because of the much faster dimer dissociation rate (Supplemental Figure 2A). Instead, the smallest entry point for accretion was a 3 tall, 2 wide “hexamer” of αβ-tubulins that was formed by association of two tubulin trimers. Dissociation of the hexamer into two trimers still occurred at an appreciable rate (Supplemental Figure 2B), but was slow enough to occasionally permit a new tubulin layer on its top or bottom edge, producing a 4 tall, 2 wide “octamer” (Supplemental Figure 2C). Representative sequences initiated from the octamer revealed the “stairstepping” hallmark of layer accretion (Figure 2C), with oligomers growing longer before they grew wider (Figure 2D, top path). This preference for longitudinal growth was more pronounced than with the previously assumed parameters (Rice et al., 2021)(Figure 2D, bottom path), and the weaker lateral interactions meant that initiation of a third lateral layer required a larger precursor oligomer (Figure 2E-F). Thus, our simulations show that lateral growth is an even greater kinetic obstacle than previously appreciated, and that αβ-tubulin trimers initiate lateral growth and are critical intermediates in the assembly pathway.

### GTPase activity most destabilizes the narrow intermediates that initiate lateral growth

The assembly-dependent GTPase activity of tubulin weakens tubulin:tubulin interactions and ultimately causes catastrophe (reviewed in (Brouhard and Rice, 2018; Gudimchuk and McIntosh, 2021)) but the mechanism by which GTPase antagonizes microtubule nucleation remains poorly understood (Roostalu et al., 2020). To determine how GTPase would influence the ‘all GTP’ assembly pathway described above, we added a GTP hydrolysis reaction to the model. In our implementation, a variable first-order rate constant sets the timescale for GTP to GDP conversion at a tubulin:tubulin interfaces, and two fixed parameters specify how GDP mainly weakens lateral interactions while weakening longitudinal interfaces more modestly. The assumption that GDP primarily weakens the lateral interaction (Mondal et al., 2025) implements a mechanism that is consistent with single-molecule measurements of how GDP affects tubulin:microtubule interactions (Figure 3A) but is a departure from what we have assumed previously (Cleary et al., 2022; Kim and Rice, 2019; McCormick et al., 2024; Piedra et al., 2016).

**Figure 3.**
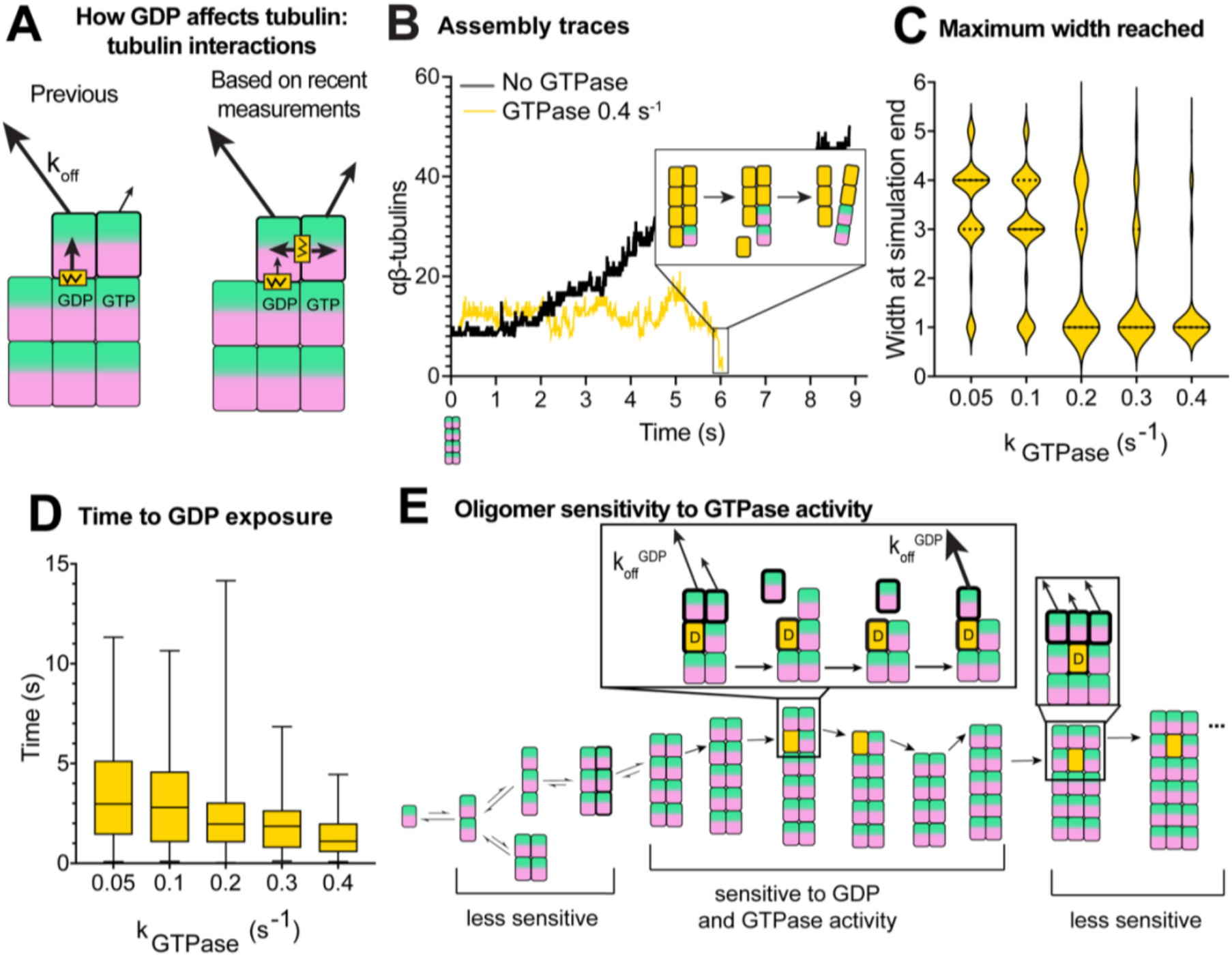
GTPase activity causes layer erosion. **A)** Cartoon of our prior model for the effect of GDP-tubulin and our new, current model. Cartoon showing that GTPase activity converts GTP to GDP and affects either longitudinal (old model) or both longitudinal and lateral interfaces (new model) of the tubulin sitting on the interfacial nucleotide, as well as the lateral interfaces of the nearest neighbor next to the interfacial tubulin. **(B)** Tubulin versus time trace without GTPase activity (black) and with (0.4 s^−1^) GTPase activity (gold). Assembly sequence with GTPase activity shows backtracking down to one αβ-tubulin, in which GTPase activity causes GDP-tubulin accumulation which erodes existing layers in narrow oligomers, leading to disassembly. **(C)** shows the maximum width achieved by the oligomer during the simulation, 100 simulations per GTPase rate, and whether those simulations overcame GTPase activity or disassembled back to one αβ-tubulin. **D)** shows the time to exposure of GDP on the plus-end decreases as GTPase rate increases. **E)** Simplified assembly sequence showing that the earliest, shortest-lived oligomers (left side) are less sensitive to GTPase activity and GDP, as are the wider oligomers (right side). Narrow, long oligomers (center) are the most sensitive because they are long-lived enough to accumulate GDP but narrow enough that each αβ-tubulin is not entirely surrounded in the polymer.

To gain insight into how GTPase activity affects spontaneous assembly, we performed simulations using GTPase rates between 0 and 0.4 s^−1^, in-line with experimental estimates (Caplow and Shanks, 1996; Carlier and Pantaloni, 1981; Duellberg et al., 2016; Roostalu et al., 2020; Seetapun et al., 2012). Oligomers with short lifetimes compared to the timescale for GTPase activity should be unaffected. This was borne out in simulations: dimers, trimers, and the two-tall two-wide tetramer were unaffected. Accordingly, to determine how GTPase activity was impacting the assembly pathway, we performed simulations initiated from the smallest stable species long-lived enough to grow, a four-tall, two-wide octamer. As GDP-tubulin accumulates, simulations revealed that the oligomer “erodes” and disassembles back down to one αβ-tubulin (Figure 3B). Faster simulated GTPase rates greatly reduced the maximum width reached (Figure 3C) and decreased the time that it took to expose a GDP-tubulin on the oligomer’s plus-end (Figure 3D).

The simulations revealed a kinetic race between accretion of new layers and GTPase-induced destabilization and disassembly. With GTPase activity, oligomers acquire new layers as GDP-tubulin accumulates inside and eventually becomes exposed on the plus-end (Figure 3E). Exposure of GDP-tubulin poisons new growth and allows previously buried GDP-subunits to dissociate. This is reminiscent of the way that GDP-exposure is proposed to be an early step in catastrophe (Bonventre et al., 2026; Piedra et al., 2016), but the effects for tubulin oligomers are likely to be much more severe, because the proportion of completely surrounded subunits is much smaller than in a microtubule. Small, narrow oligomers are most impacted by GTPase because they grow more slowly and contain a larger proportion of incompletely surrounded edge subunits (Figure 3E). Thus, the narrow (two-protofilament) oligomers that are most sensitive to GTPase activity and poisoning by GDP-tubulin are the same ones that dominate the early stages of spontaneous assembly. GTPase activity causes these intermediate species to disassemble before they can ‘outrace’ GDP-mediated layer erosion. Our simulations therefore revealed that GTPase activity has outsized consequences for the critical oligomers that initiate layer accretion.

### Templated nucleation enhances lateral growth and consequently buffers against destabilization by GTPase

Determining the kinetic bottlenecks and assembly pathways of spontaneous nucleation, and how they are affected by GTPase activity, provides an opportunity to investigate how nucleation templates like γ-TURC overcome them. To mimic the activity of a nucleation template, we performed simulations starting from fixed (non-dissociating) templates of varying width (1 to 13 subunits)(blue, Figure 4A). We used the same longitudinal interaction affinity between αβ-tubulins for the template tubulins and ran simulations with or without GTPase activity (GTPase rate of 0.4 s^−1^). The template tubulins were not allowed to undergo GTPase activity.

**Figure 4.**
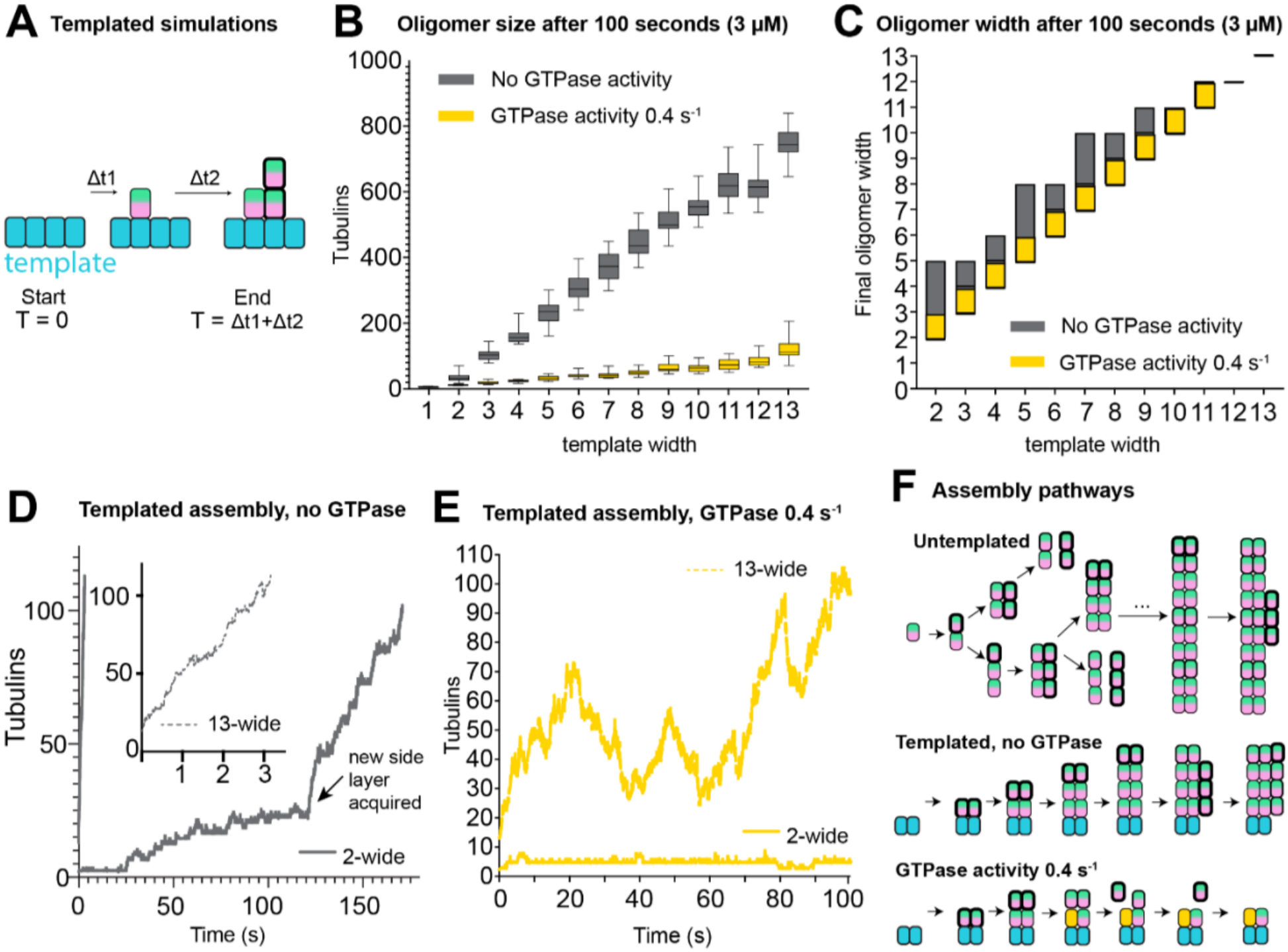
Templated nucleation promotes lateral growth and template width must be sufficient to counteract GTPase-mediated layer erosion. A) cartoon showing that templated nucleation is modeled using “gamma tubulin” (blue) which does not dissociate or undergo GTPase activity. (B) Oligomer size after 100 seconds of assembly time as a function of template width. (C) Oligomer width after 100 seconds of assembly time as a function of template width. (D) Assembly traces from a two-wide template (solid trace) and a 13-wide template in the presence (dashed trace) in absence of GTPase activity. (E) Assembly traces from a two-wide template (solid trace) and a 13-wide template (dashed trace) in the presence of GTPase activity. (F) Summary cartoon showing simplified assembly sequences for untemplated (without GTPase), templated (without GTPase), and templated with GTPase pathways. Template is shown in blue, and GDP-tubulin is shown in yellow.

We found that templates bypassed the kinetic barriers to assembly, consistent with prior work (Figure 4B) (Rice et al., 2021). In the ‘no GTPase’ simulations, even a 2-wide template was sufficient to stabilize small narrow intermediates and allow them to grow taller and wider (Figure 4B-C). Wider templates were more effective at enhancing assembly, as expected, but examining the fold change in final oligomer size as a function of template width showed diminishing returns at widths greater than seven (Supplemental Figure 3A-C). Thus, even partial templates can be potent nucleators (Leguy et al., 2000), and perhaps this helps understand the observation that γ-TuRC stabilizes an αβ-tubulin oligomer approximately 6–7 protofilaments wide during templated nucleation (Consolati et al., 2020; Wieczorek et al., 2020; Liu et al., 2020; Thawani et al., 2020).

The pathway of assembly depended on template width. Without GTPase activity, a two-wide template produced the slow “stairstepping” assembly trace of layer accretion (bottom trace, Figure 4D) whereas a thirteen-wide template exhibited steady growth (8.3 tubulins per second) close to the theoretical rate of subunit capture (8.7 tubulins per second) at 3 µM (Figure 4D, top trace). With GTPase activity, two-wide templates were not sufficient to counteract GDP-mediated erosion (bottom trace, Figure 4E) because oligomers accumulated GDP-tubulin and this frustrated further longitudinal growth once exposed on the polymer’s end and impeded lateral growth near a GDP-tubulin interface on the side. In contrast, a 13-wide template promoted lateral growth early and supported continued, though intermittent, growth in presence of GTPase activity (top trace, Figure 4E). Wider templates thus overcome the affinity-based obstacles to lateral growth and also provide an alternative pathway less reliant on the narrow oligomers that are most sensitive to GTPase activity (Figure 4F).

## Discussion

Microtubule nucleation is a fundamental, difficult-to-observe process that ultimately derives from interactions between αβ-tubulin heterodimers (Brouhard and Rice, 2018; Erickson and Pantaloni, 1981; Kuchnir Fygenson et al., 1995; Voter and Erickson, 1984). The dynamics of microtubule ends have been studied extensively (reviewed in (Gudimchuk and McIntosh, 2021; McIntosh, 2025)), but less is known about spontaneous and untemplated nucleation (Brouhard and Rice, 2018; Kuchnir Fygenson et al., 1995; Voter and Erickson, 1984). Building on recent measurements that quantified the strength of αβ-tubulin:microtubule interactions (Mondal et al., 2025), we used kinetic Monte Carlo simulations to provide fresh mechanistic insight into microtubule nucleation: the pathways that dominate self-assembly, how they are affected by GTPase activity, and how templates overcome their intrinsic barriers.

Our simulations reveal that the entry point for committing assembly to productive growth changes with the strength of αβ-tubulin:αβ-tubulin interactions. Stronger longitudinal and weaker lateral contacts favor increased populations of protofilament-like oligomers, whereas stronger lateral contacts decrease the minimum size at which an oligomer becomes stable (Figure 5). Recent measurements (Mondal et al., 2025) yielded strong longitudinal and weak lateral interactions, so the entry point to productive assembly (four αβ-tubulins tall by two-wide) is larger than in prior work (two-tall by two-wide) (Rice et al., 2021).

**Figure 5.**
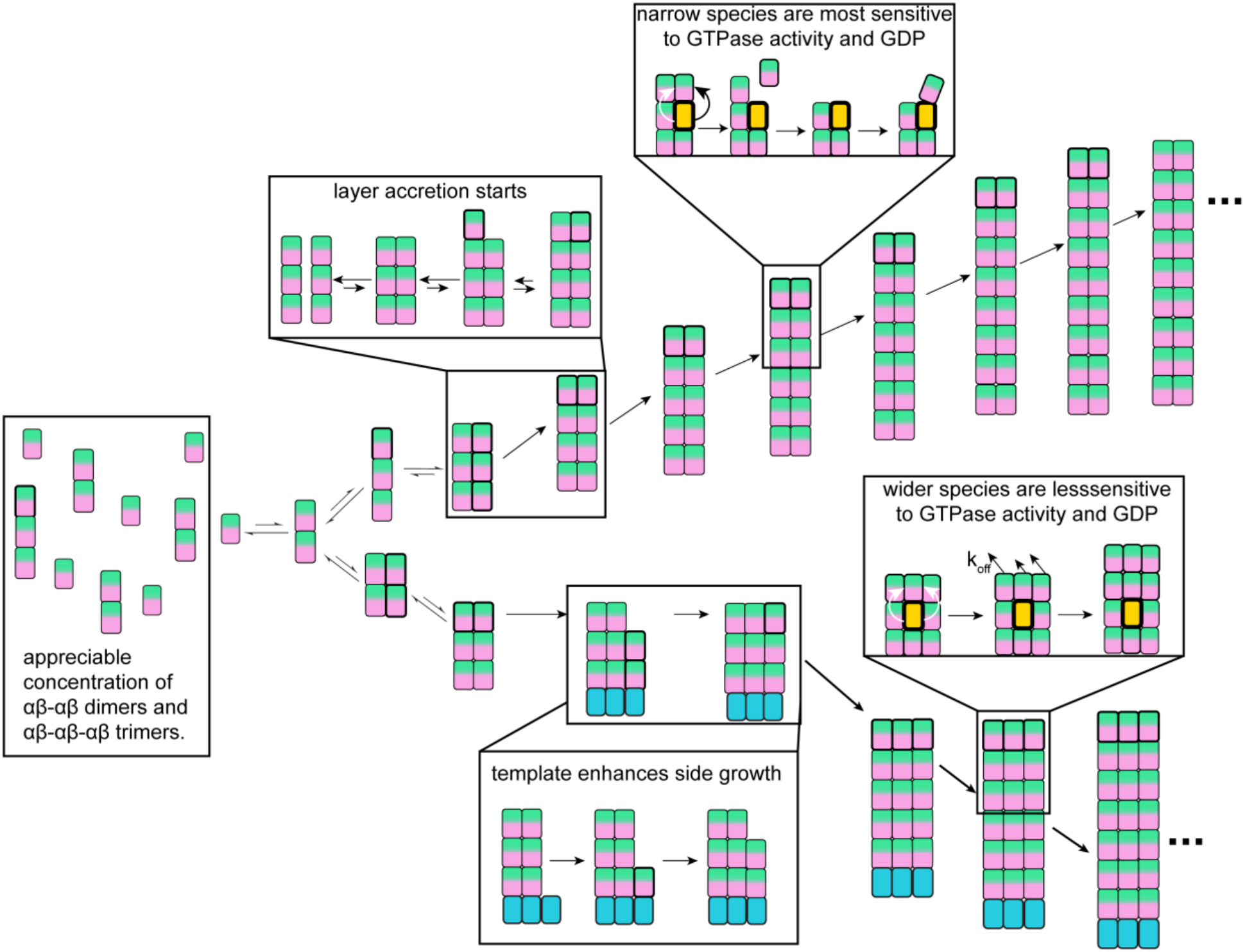
Spontaneous assembly is inhibited by GTPase-induced layer erosion. Assembly begins from unpolymerized αβ-tubulin. Strong longitudinal (head-to-tail) contacts result in an appreciable concentration of αβ-αβ dimers and αβ-αβ-αβ trimers available to add to the oligomer. Untemplated assembly proceeds by layer accretion with an entry point of (2,4) to productive assembly. These narrow oligomers are highly sensitive to GTPase activity and GDP-tubulin. New side layers are primarily initiated by αβ-αβ-αβ trimers. Stochastic tubulin multimer addition accounts for the slow initiation of new side layers. A template (blue boxes) greatly increases probability of growing wider by providing a platform for lateral growth, and wider oligomers are less sensitive to GTPase activity because tubulins on a GDP-interface are more likely to be completely “surrounded” by neighboring tubulins in the polymer.

Once a stable oligomer is reached, early assembly is dominated by narrow, two-wide intermediates that acquire new side layers through slow, stochastic multimer reactions. These narrow αβ-tubulin oligomers, as well as the addition of αβ-tubulin multimers, are consistent with negative stain EM images of spontaneous assembly intermediates with Drosophila tubulin (Ayukawa et al., 2021; Mozziconacci et al., 2008). Nonetheless, αβ-multimer addition and loss are not typically considered in models of microtubule elongation. Our simulations show that they are a dominant pathway towards lateral growth and a way in which narrow oligomers fall apart.

Nucleation templates can stabilize early intermediates by providing a platform that accelerates lateral growth while also preventing subunit loss from their minus ends (Figure 5). Our simulations suggest that template width controls whether early assemblies begin from narrow, erosion-prone geometry or a wider and more stable configuration. In addition, in spontaneous nucleation a new side layer must be initiated by a αβ-tubulin multimer. In templated nucleation, that process can be initiated by a single αβ-tubulin, providing a much faster pathway for growing wider. This provides a concrete example of how stabilizing lateral αβ-tubulin interactions can be an effective strategy for microtubule nucleation (Chen et al., 2019; Manka and Moores, 2018; McManus et al., 2026; Zhang et al., 2017).

In addition to reconciling simulated assembly pathways with the sparse data available about intermediates, our simulations provide entirely new insights about how GTPase activity antagonizes nucleation. GTPase-activity impacts long, narrow intermediates by weakening lateral interactions, frustrating lateral growth, and eroding tubulin layers from the exposed edges. Exposure of GDP-tubulin on the plus-end of assembly intermediates can poison protofilament growth analogous to the way it can promote catastrophe on the microtubule end (Bonventre et al., 2026; Caplow and Shanks, 1996; Cleary et al., 2022; Piedra et al., 2016). This may be one way that CLASP-family proteins could facilitate nucleation, by accelerating GDP-to-GTP exchange on tubulin (Aher et al., 2018; Bonventre et al., 2026; Efimov et al., 2007), which restores stronger polymerization interfaces and enables layer accretion to continue. More generally, factors that prevent GDP-interface exposure or reverse its effects may promote nucleation by protecting the rate-limiting intermediates from GTPase-mediated poisoning.

Our model assumes that the affinities measured for αβ-tubulin:microtubule interactions (Mondal et al., 2025) also apply to spontaneous αβ-tubulin:αβ-tubulin interactions. Interactions in small oligomers could differ in strength because αβ-tubulin may adopt states of intermediate curvature, with consequences for both longitudinal and lateral interactions. The model does not explicitly model curvature and straightening, as it would require interaction energies and transition rates that are not yet well constrained. However, the flexibility of the model allows new insight from improved experiments and computational simulations to be easily incorporated into future work. Experimentally, the model predicts that conditions increasing the abundance and lifetime of protofilament-like αβ-tubulin multimers, and strengthening lateral contacts, should enhance spontaneous assembly.

Our results provide what we believe to be the most comprehensive biochemical picture of the earliest events in microtubule nucleation. The new insights include the critical contribution of αβ-oligomer:αβ-oligomer reactions and the outsized effect of GTPase on the two-protofilament oligomers that initiate the layer accretion pathway. The simulations also show that by providing an alternative and much faster route to lateral growth, nucleation templates overcome both obstacles.

## Acknowledgements

This study was supported by NSF Award 2234112 and 2017687 to LMR, and by an NSF Postdoctoral Research Fellowship in Biology (Award 2209298) to LAM.

## Methods

### Simulating untemplated or templated microtubule assembly

Simulations of templated and untemplated microtubule assembly were performed using greatly extended versions of kinetic Monte Carlo simulations used by us for prior work (Cleary et al., 2022; Kim and Rice, 2019; McCormick et al., 2024; Mickolajczyk et al., 2019; Piedra et al., 2016). The base code performs kinetic Monte Carlo simulations of microtubule assembly with one event per frame of the simulation. Allowed events in the simulations described here are association (αβ ‘monomer’, αβ-αβ ‘dimer’, αβ-αβ-αβ ‘trimer’), dissociation (αβ ‘monomer’, αβ-αβ ‘dimer’, αβ-αβ-αβ ‘trimer’), and GTPase activity (converts GTP-tubulin to GDP-tubulin). First-order association rate constants for each species were calculated using the bimolecular rate constant per protofilament (k_on_) and the concentration of αβ-tubulin. Heterodimer dissociation rate (k_off_) from a particular site was calculated using the interaction affinity (K_D_) at that site, which is derived from the number and type of tubulin:tubulin interactions at the site. Analysis programs were written in bash. The basic features of the simulation code are summarized in Supplemental Figure 1.

To simulate spontaneous, untemplated assembly, simulations were altered to begin either from a single unpolymerized αβ-tubulin, or from a user-given configuration of αβ-tubulins. Unlike prior versions of the code, “pure lateral” associations, where the αβ-tubulin associates to the side of a neighbor without an αβ-tubulin above or below it, were allowed. New αβ-tubulins and tubulin oligomers were allowed to add to the oligomer from the top or bottom, or side-to-side. Minus-end-type interactions (where an αβ-tubulin adds from below the oligomer) used the same on-rate constant as for the plus-end-type interactions (where the αβ-tubulin adds from the top of the oligomer). As described in prior work, simulations used an interface-acting nucleotide mechanism (McCormick et al., 2024). GTPase activity was simulated with a first-order rate constant (k_GTPase_) that stochastically converts GTP-tubulin to GDP-tubulin. In addition to weakening the longitudinal interaction, in contrast to prior work (Cleary et al., 2022; Kim and Rice, 2019; McCormick et al., 2024; Mickolajczyk et al., 2019; Piedra et al., 2016), GDP-tubulin was also allowed to weaken the lateral interactions of the interfacial αβ-tubulin, as well as the side-to-side neighbors of the interfacial αβ-tubulin (Mondal et al., 2025).

### Constraining biochemical parameters for simulations

Biochemical parameters were initially constrained using parameters from prior mass-action simulations of spontaneous assembly (k_on_ 1.0 µM^−1^ s^−1^, K_D_^long^ 3.8 mM, K_D_^corner^ 12 nM, K_D_^lat,dimer^ 75.7 µM) (Figure 1) (Rice et al., 2021). In the simulations presented in Figure 1, trimer (αβ-αβ-αβ) addition and loss were not allowed, and trimers were not included in the calculations of concentrations of αβ “monomer” or αβ-αβ “dimer”. For later sets of simulations (Figures 2-4), the biochemical parameters, as well as the GDP weakening factor, were constrained using biochemical measurements from (Mondal et al., 2025) (k_on_ 0.5 µM^−1^ s^−1^, K_D_^long^ 27 µM, K_D_^corner^ 57 nM, K_D_^lat,dimer^ 98 mM, K_D_^lat,trimer^ 0.21 mM). In the latter sets of simulations, trimer addition and loss were allowed, and trimers were accounted for in calculations of the concentrations of αβ “monomers” and αβ-αβ “dimers”. Untemplated simulations were performed at 10 µM tubulin, and templated simulations were performed at 3 µM tubulin. GTPase rates were tested between 0 and 0.4 s^−1^, in-line with current estimates of GTPase rates within a microtubule between 0.1 – 0.5 s^−1^ (Caplow and Shanks, 1996; Carlier and Pantaloni, 1981; Duellberg et al., 2016; Roostalu et al., 2020; Seetapun et al., 2012). For simulations to generate flux beginning from a single unpolymerized αβ-tubulin, approximately 24 hours of simulation time was allowed, and the simulation stopped if the oligomer achieved more than four αβ-tubulins. For other sets, the simulations were initiated from a user-given configuration and allowed to grow for a set amount of time, or stop if the oligomer disassembled back down to a single αβ-tubulin.

---

**Supplemental Figure 1.**
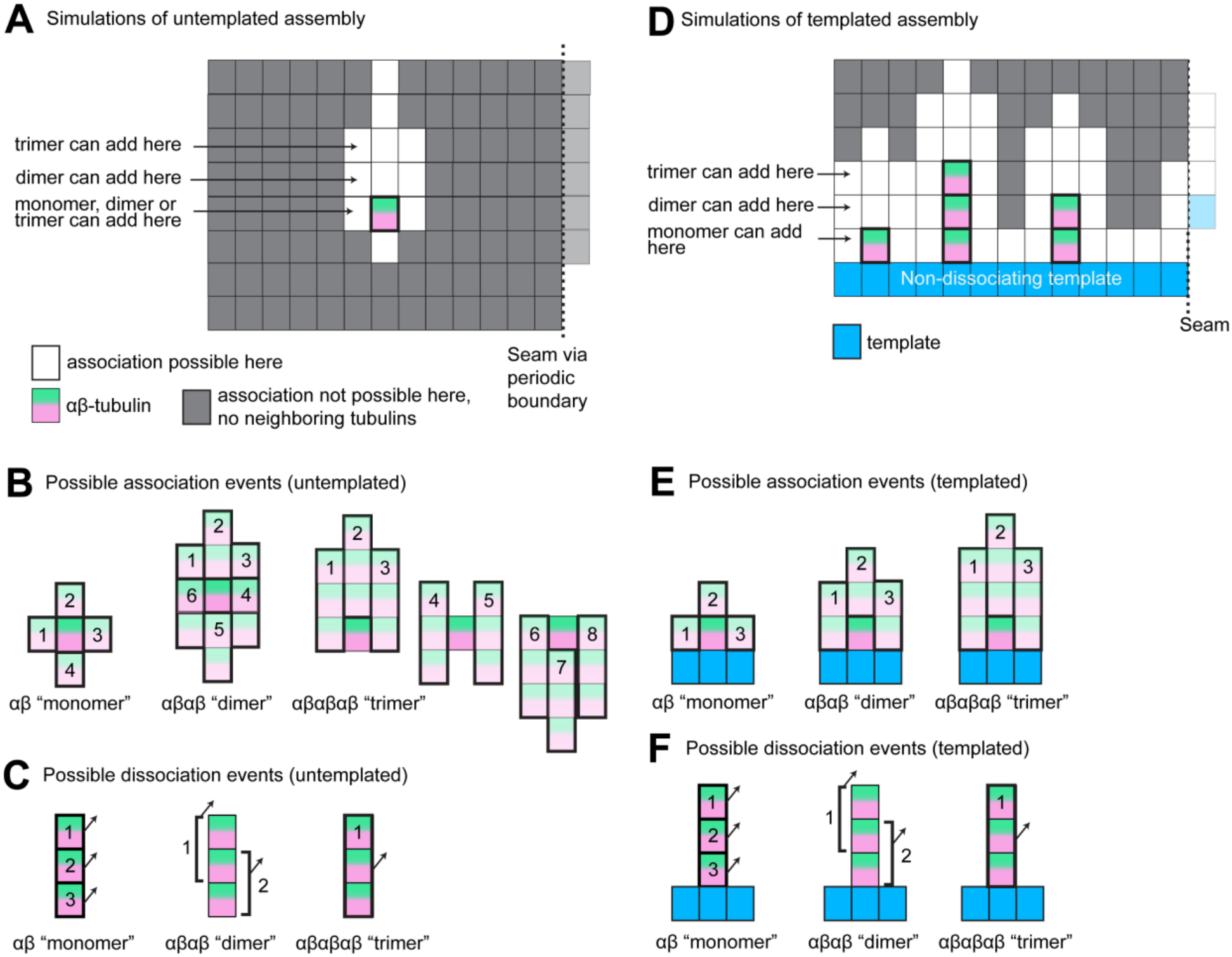
Simulating templated or spontaneous, untemplated microtubule nucleation. **(A)** Simulations of untemplated nucleation begin from a single unpolymerized αβ-tubulin. Gray boxes denote that no association is possible due to lack of neighboring αβ-tubulins. White boxes denote that an association event is possible. The pink and green box notes a position occupied by αβ-tubulin. The seam is modeled as a periodic boundary (dashed line). **(B)** it is possible for an αβ-tubulin monomer (αβ), dimer (αβ-αβ), and trimer (αβ-αβ-αβ) to associate if there are enough neighbors and available space. **(C)** It is possible for αβ-tubulins to dissociate as a monomer, dimer or trimer. **(D)** Simulations of templated nucleation begin with a non-dissociating template (blue) and a sequence of possible events. Note that multiple αβ-tubulins (pink-green) are shown as already added here to illustrate where possible neighboring tubulins can add. White boxes denote that it is possible to add an αβ-tubulin here. Gray boxes note where it is not possible to add an αβ-tubulin due to lack of neighboring αβ-tubulins. **(E)** In templated simulations it is possible for an αβ-tubulin monomer (αβ), dimer (αβ-αβ), and trimer (αβ-αβ-αβ) to associate if there are enough neighbors and available space. **(F)** The same dissociation events are possible.

**Supplemental Figure 2.**
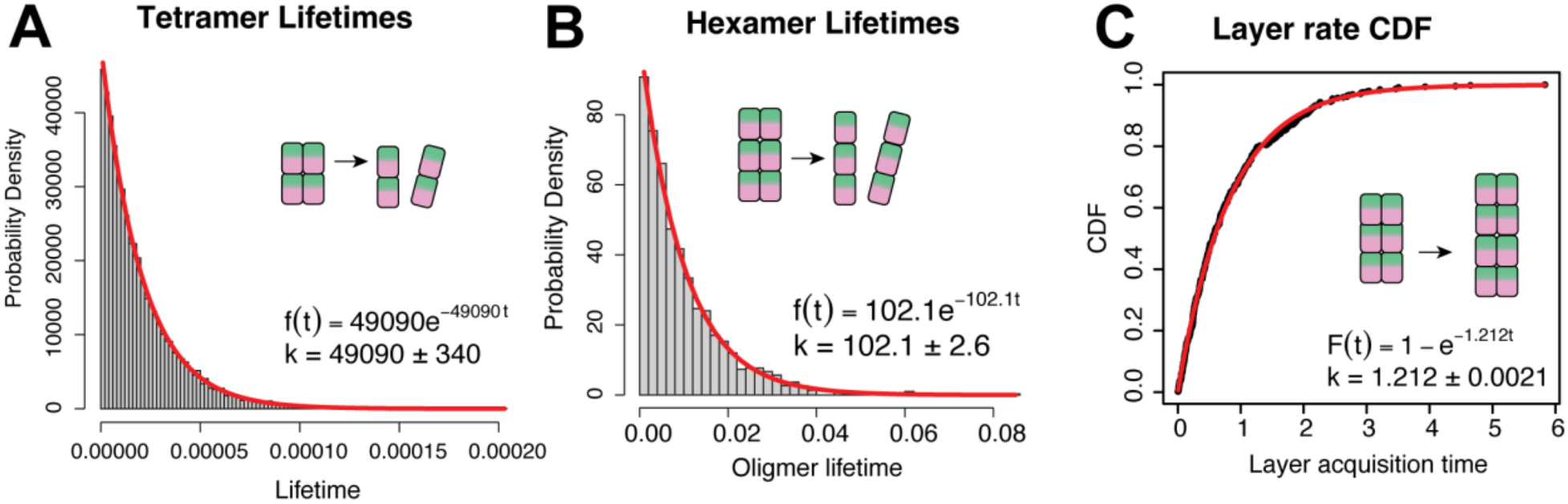
Hexamer, tetramer lifetimes and layer acquisition rates with new biochemical parameters. **(A)** histogram showing the lifetimes of the tetramer using the updated biochemical parameters for tubulin:tubulin interactions and the on-rate constant. “k” denotes the fitted dimer off-rate in units per second. **(B)** histogram showing the lifetimes of the hexamer using the updated biochemical parameters; “k” denotes the fitted trimer off-rate in units per second. **(C)** shows the rate of a hexamer acquiring a new tubulin layer on the top or bottom edge with the new parameters, in simulations where the hexamer is not allowed to dissociate but new tubulin layers are allowed to add on the top or bottom edge. “k” denotes the rate of layer addition.

**Supplemental Figure 3.**
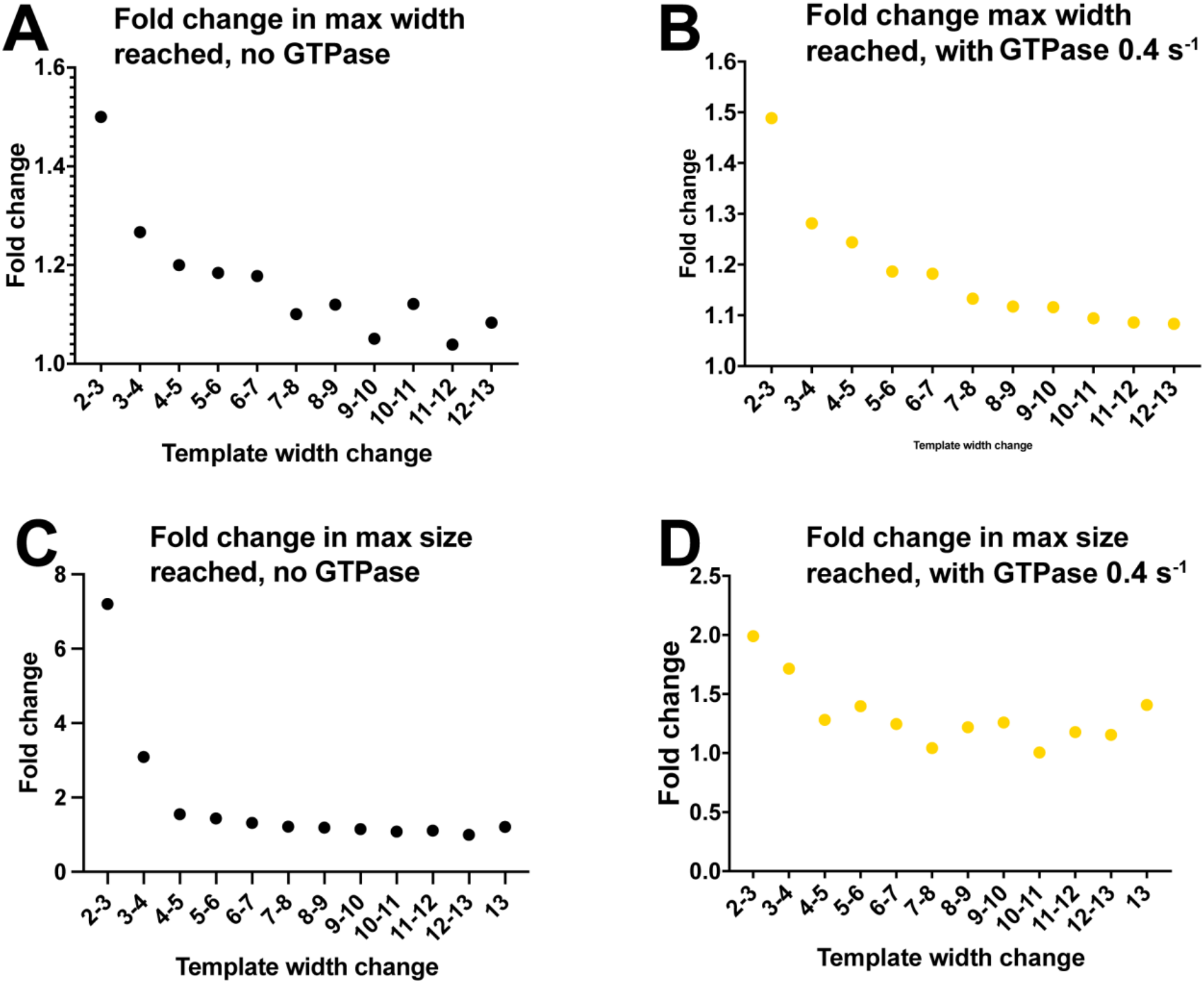
The fold change in maximum oligomer width or size reached in 100 seconds with or without GTPase activity at 0.4 s^−1^. **(A)** Fold change in the maximum oligomer width reached in 100 seconds of simulation time without GTPase activity or **(B)** with GTPase activity at 0.4 s^−1^, as a function of the change in template width (*e.g.* 2-3 denotes fold change calculated from width reached with a 3-wide template from that reached with a 2-wide template). **(C)** Fold change in maximum oligomer size reached in 100 seconds of simulation time without GTPase activity or **(D)** with GTPase activity at 0.4 s^−1^, as a function of the change in template width. 20 independent simulations were performed per template width.

